# Transcription-calibrated candidate noncoding RNAs and unannotated protein families across 479 complete archaeal genomes

**DOI:** 10.64898/2026.12.26.776832

**Authors:** Ahmad Aziz, Hira Tehreen

## Abstract

Archaeal noncoding RNAs are sparsely annotated, about a fifth of predicted archaeal proteins match no Pfam family, and candidates from comparative genomics are rarely tested against transcription data. We took 479 complete archaeal genomes, covering about 390 species in 135 genera and 1,361,739 predicted proteins, and built two candidate sets: conserved intergenic regions grouped into 10,674 families, and 260,562 proteins that no Pfam family matches. We then mapped 64 public RNA-seq runs from 22 species, determined the strandedness of each run from its coding-strand bias, and scored transcription in a candidate region only when the region carried its own coverage peak at least three times above both flanks. Signal was judged against other intergenic regions of the same genome, adjusted for length.

Of 9,943 candidate regions that could be tested, 671 carried signal where 438 were expected from the background model. Candidate regions annotated in Rfam were recovered at 35.2%, against 6.5% for the remaining candidates (odds ratio 7.8, p = 1.4 x 10^-15), and the candidate set as a whole was enriched over other intergenic regions (Cochran-Mantel-Haenszel odds ratio 1.83, p = 7.9 x 10^-16). Thirty regions carried signal in two species, 161 in two or more independent studies of one species, and 480 in a single study. Fifteen candidate families had signal in two species against about one expected by chance; two passed a 5% false discovery rate, one a known C/D box RNA and one a protein-like region; neither remains significant in a sensitivity analysis restricted to runs meeting the primary selection criteria.

Among the unannotated proteins, 88,729 sequence families included 3,226 present in at least ten species, of which 2,151 are dark: fewer than 30% of their members carry an informative UniProt name and fewer than 10% an InterPro signature. We obtained AlphaFold models for 296 of these and found conserved gene neighbours across at least two archaeal orders for 320 families. For 118 families, the representative sequence has no detectable homolog in 1.8 million archaeal UniProt entries or in 576,073 reviewed Swiss-Prot entries, and the family has a median dN/dS below 0.5 (median pairwise p < 0.05). Reading the same alignments one or two bases out of frame reduced the share of families with dN/dS below 0.5 from 47% to 3% and 2%.

The transcription-calibrated candidate set and the archaeal family catalogue are released as supplementary tables.

## Introduction

Archaeal genomes are well sequenced and incompletely annotated. Across the 479 complete genomes analysed here, 19.1% of predicted proteins match no Pfam family. The noncoding RNA repertoire is less complete still: classes such as C/D box and H/ACA box sRNAs, RNase P RNA, SRP RNA and CRISPR arrays are well described, while the trans-acting sRNAs that regulate gene expression have been studied in detail in only a few model organisms (Gelsinger and DiRuggiero 2018).

**Figure 1.**
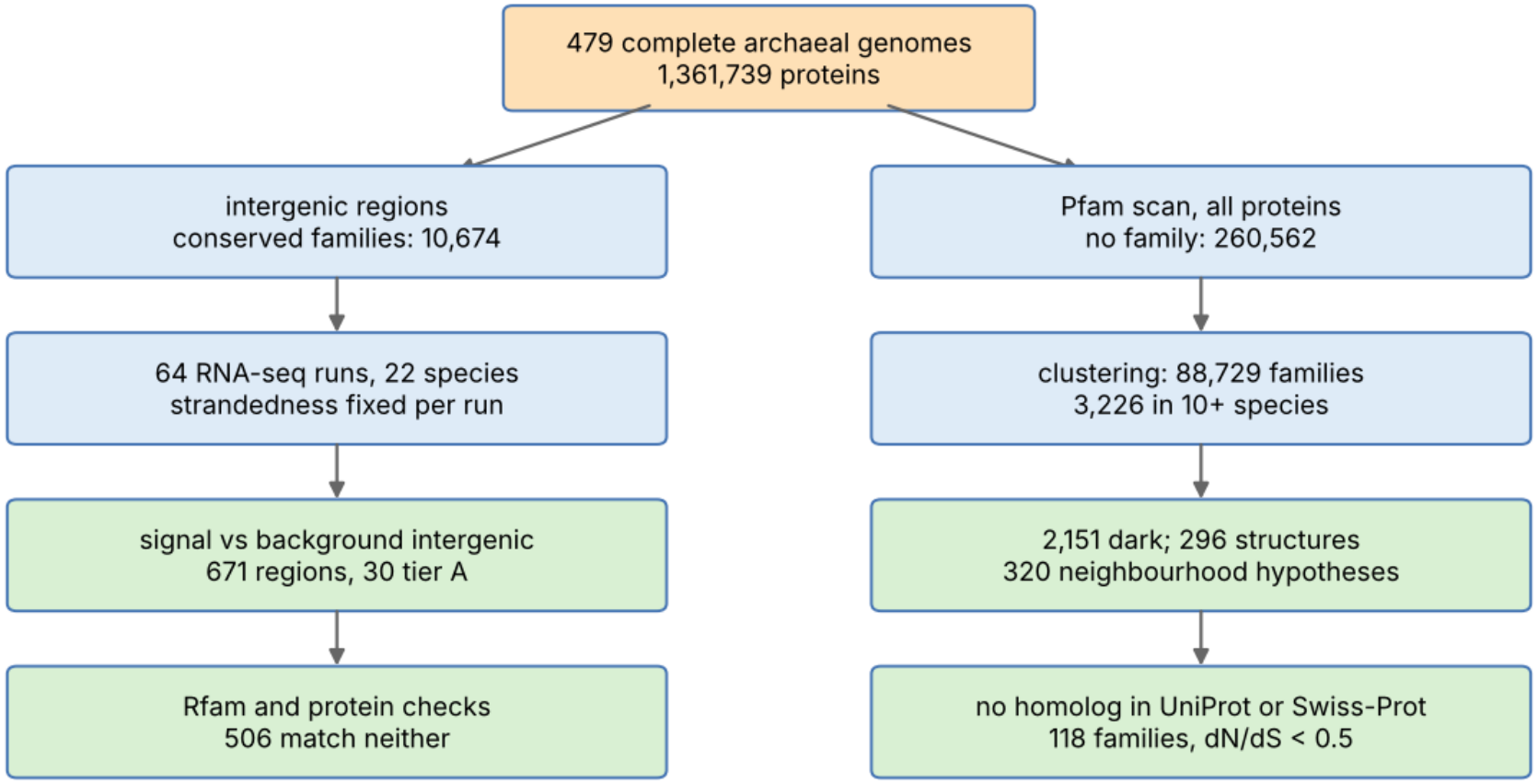
Study design. The intergenic branch ends in transcription-calibrated candidates; the protein branch ends in families with no detectable homolog.

Two lines of work address this gap. Comparative genomics searches conserved intergenic regions and has produced structured RNA candidates in bacteria, archaea and metagenomes (Weinberg et al. 2010; Fremin and Bhatt 2021), and a recent repertoire across 270 archaeal genomes reports 33 ncRNA classes (Arias-Carrasco et al. 2025). This route scales to many genomes but by itself does not show that a candidate is transcribed. Transcriptomics gives that evidence but has covered fewer archaea. Deep sequencing of the Methanosarcina mazei transcriptome predicted 208 sRNA candidates (Jager et al. 2009), and a survey of 413 public RNA-seq datasets from 37 bacterial and archaeal strains reported 844 candidates in bacteria and 78 in archaea (Lindgreen et al. 2014).

Combining the two is harder than it looks, for three reasons that this study addresses directly. Transcription in prokaryotes is pervasive, so an absolute read threshold marks almost any region as expressed once sequencing is deep enough; a candidate must therefore be judged against a background of regions that are not candidates. Library strandedness is not recorded consistently in public archives, and a run whose reads lie on the opposite strand will place signal on the wrong strand of every region. And replicates of one experiment share whatever bias that experiment carries, so reproducibility is better measured across independent studies.

The protein side of the annotation gap has been studied at much larger scale than complete archaeal genomes allow. An analysis of nearly 400 million genes from metagenome-assembled, single-cell and reference genomes identified 404,085 gene families found only in uncultivated taxa, using dN/dS and conserved gene neighbourhoods to support them (Rodriguez del Rio et al. 2024). A framework over more than 415 million genes partitioned microbial coding sequence space into known and unknown parts (Vanni et al. 2022), and structure-based clustering of the AlphaFold database has described many protein clusters that lack annotation (Barrio-Hernandez et al. 2023). Our protein analysis is an archaea-specific, complete-genome complement to this work and not a new approach.

### Annotation of 479 complete archaeal genomes

The genome set covers 479 complete assemblies, about 390 species in 135 genera, dominated by Methanobacteriota (369 genomes) and Thermoproteota (67), with Nitrososphaerota (25), Thermoplasmatota (6), Promethearchaeota (5), Candidatus Nanohalarchaeota (4), Microcaldota (2) and Nanobdellota (1) making up the rest.

Of the 1,361,739 predicted proteins, 597,536 took their Pfam annotation from the cross-references of an identical UniProt entry. The other 764,203, which include every protein in the unannotated set, were searched directly against Pfam 39.0 with family gathering thresholds.

| Proteins | Count | Share |
|---|---|---|
| With a Pfam family | 1,101,177 | 80.9% |
| Without any Pfam family | 260,562 | 19.1% |
| In a DUF or UPF family only | 161,280 | 11.8% |

The fraction without a family varies between genomes from 7.4% to 41.9%, with a mean of 19.2%.

From the same genomes we grouped intergenic regions of at least 80 nucleotides by sequence similarity into 10,674 candidate families, the starting set for the transcription analysis below. A species tree built from 35 single-copy marker families over 4,371 alignment columns places 478 of the 479 genomes; one short record (NZ_CP145900, Haladaptatus sp. SPP-AMP-3, 299 kb, 337 predicted genes) was excluded. The tree is not fully resolved: it has 458 internal nodes, against 476 for a bifurcating tree of 478 leaves. Of the 438 internal branches with a local support value, 360 have support of 0.9 or higher.

**Figure 2.**
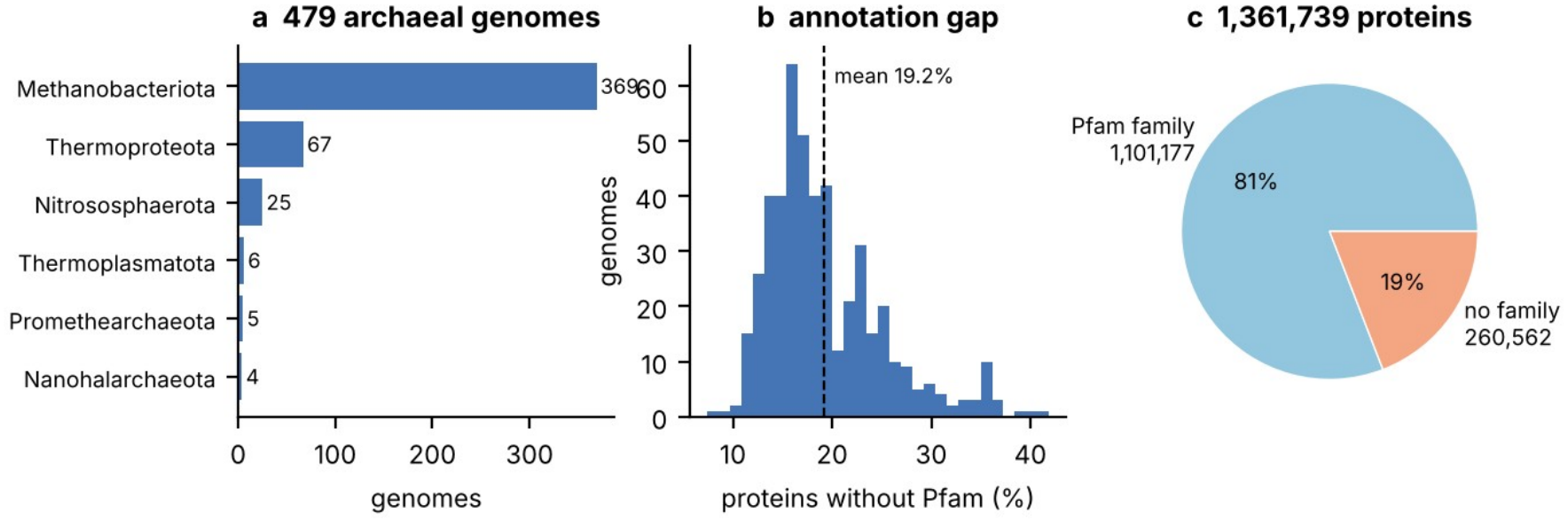
Genome set and annotation gap. Left, genomes in the six largest phyla; Microcaldota (2) and Nanobdellota (1) are not shown, and Nanohalarchaeota stands for Candidatus Nanohalarchaeota. Middle, the share of proteins without a Pfam family in each genome, mean 19.2%. Right, the split over all 1,361,739 proteins.

**Figure 3.**
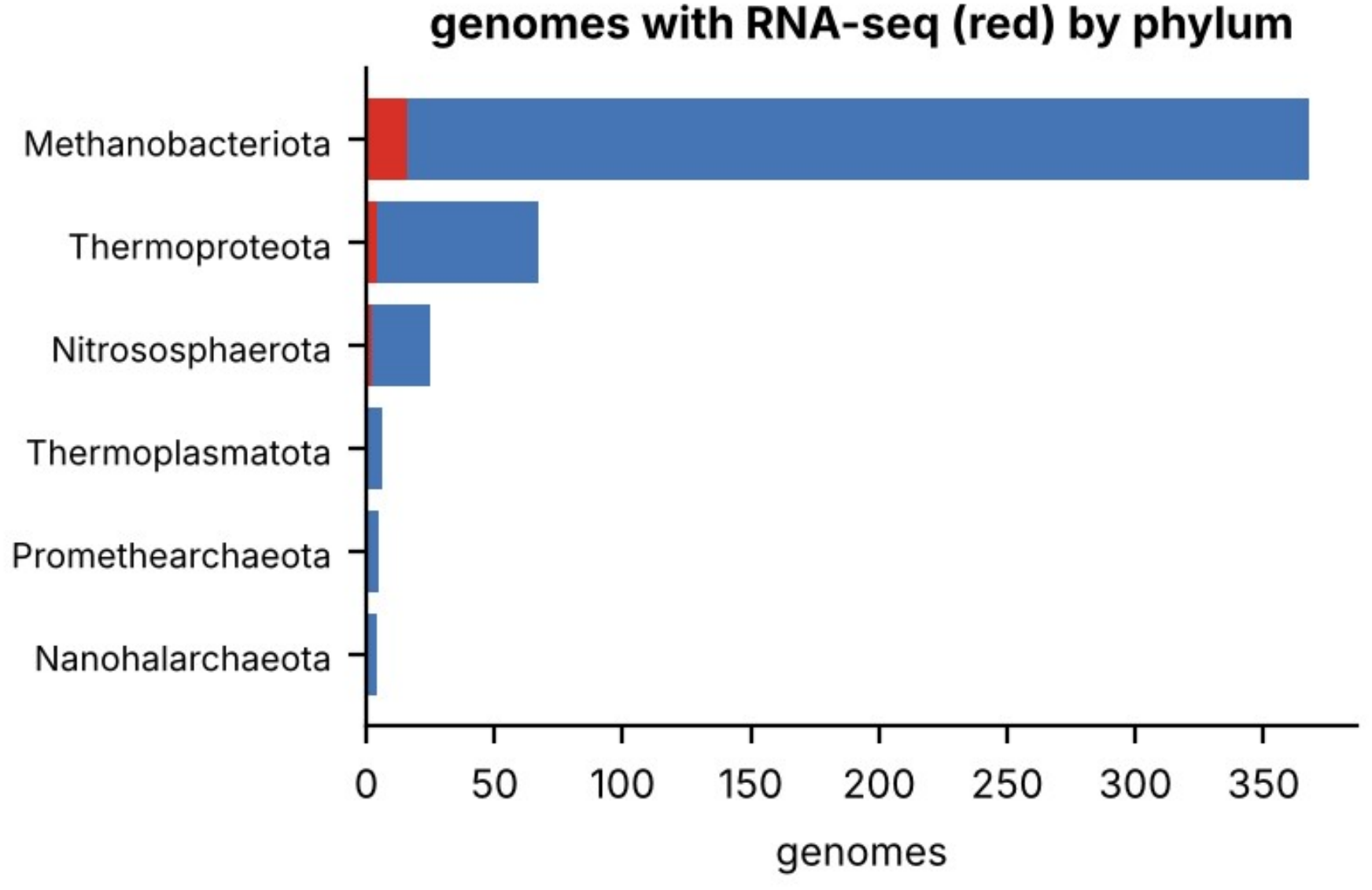
RNA-seq data exist for 22 of the 479 genomes (red), concentrated in Methanobacteriota and Thermoproteota.

### Transcription scored against a background, on the correct strand

We used 64 public Illumina RNA-seq runs covering 22 archaeal species, taking up to one million uniquely mapped reads per run. Eleven species are represented by four independent studies, one by two studies and ten by one.

Strandedness was determined rather than assumed. For each run we measured the fraction of coverage over predicted coding genes that lies on the coding strand: 44 of the 64 runs place almost all coverage on the opposite strand, 13 distribute it evenly and 7 are sense-stranded. Runs of the first group were flipped and runs of the second were scored without strand. After this step, 29 of 31 strand calls on Rfam-annotated regions agree with the strand assigned by Infernal.

A region was called transcribed in a run when the maximum 30-nucleotide mean coverage inside it reached 10 and exceeded both flanking windows by a factor of three. The flank requirement is what separates an RNA of its own from the tail of a neighbouring transcript. Each region was then compared with every other intergenic region of the same genome through a logistic model of length and genome fitted only on non-candidate regions, so the expected rate of spurious calls is set by the genome and the length class, not by a global threshold.

The test recovers known RNAs. Among candidate regions that Infernal assigns to an Rfam family, 35.2% carried signal, against 6.5% of the remaining candidates, an odds ratio of 7.8 (Fisher exact p = 1.4 x 10^-15). Across length classes and genomes, candidates were enriched over other intergenic regions with a Cochran-Mantel-Haenszel odds ratio of 1.83 (p = 7.9 x 10^-16). Excluding the 91 Rfam-assigned candidates gives an odds ratio of 1.70, so the enrichment does not rest on known RNAs. The stratified odds ratio differs from the ratio of observed to expected calls (671/438 = 1.53) and from the crude odds ratio against other intergenic regions (6.7% against 3.2%, 2.2) because it compares candidates only with regions of the same genome and length class. Rfam families with signal include HgcF, HgcG, sRNA41, sRNA154, sRNA162, HEARO, the TnpB omega RNA, the fluoride riboswitch, Pab91, sR-tMet, the C/D box sRNAs sR1/sR60, sR2, sR3, sR5, sR9, sR14, sR15, sR16, sR23, sR28 and sR33, snoR9 and snoPyro_CD.

The test also misses most known RNAs. Of 91 Rfam-annotated candidate regions that could be tested, 32 carried signal. Of the 59 that did not, 35 never reached a 30-nucleotide mean coverage of 10, and 24 reached it but failed the flank criterion. Sequencing depth and transcription running on from neighbouring genes both limit sensitivity.

**Figure 4.**
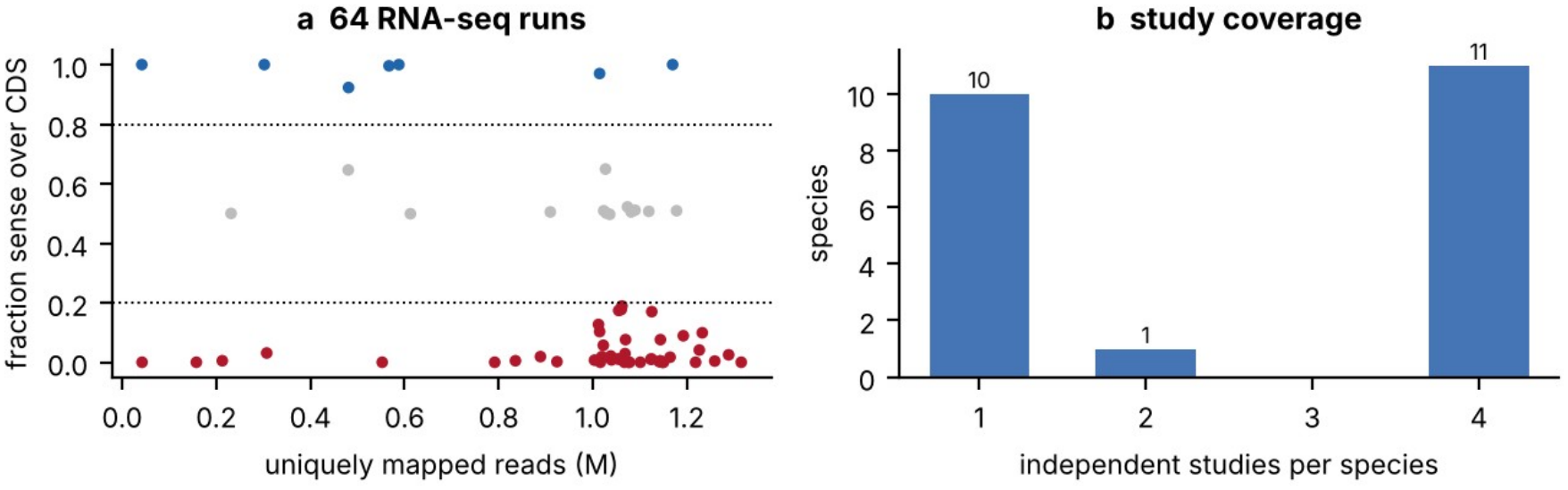
The RNA-seq runs used. Left, each run plotted by depth and by the fraction of coverage over coding genes that lies on the coding strand; 44 runs are antisense (red), 13 unstranded (grey) and 7 sense (blue). Right, independent studies available per species.

**Figure 5.**
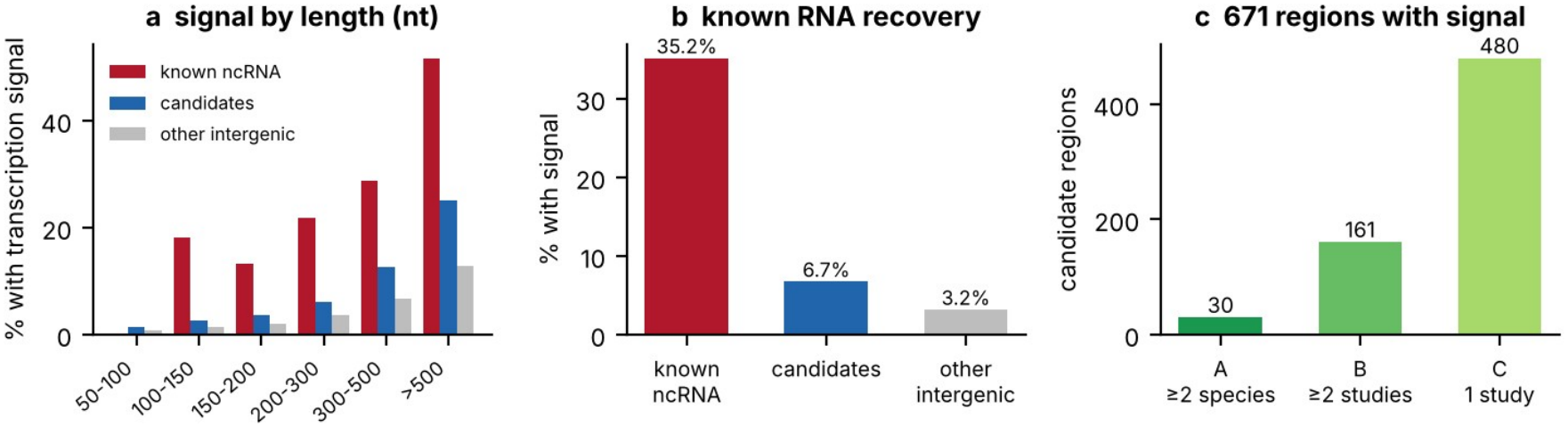
What the test recovers. Left, share of regions with signal by length class for annotated ncRNA, candidates and other intergenic regions. Middle, share with signal among Rfam-assigned candidates (35.2%) and among all candidates (6.7%); the 6.5% in the text is for candidates without an Rfam assignment. Right, the 671 signal-bearing regions by tier.

### Candidate regions, graded by the evidence behind them

Of 9,943 candidate regions in the 22 species with RNA-seq data, 671 carried transcription signal where the background model expects 438. We graded them by how the evidence repeats rather than by signal strength alone.

| Tier | Evidence | Regions |
|---|---|---|
| A | Signal in two species of the same family | 30 |
| B | Signal in two independent studies of one species | 161 |
| C | Signal in one study | 480 |

Every region was then checked against Rfam and against the archaeal proteins of this study. Of the 671, 32 fall in an Rfam family, 4 overlap CRISPR repeats, 129 align to a protein and 506 match neither. Within tier A the split is 6 known RNAs, 4 protein-like regions and 20 that match nothing. Scanning all 13,223 candidate regions of the genomes considered for mapping against Rfam assigned a non-CRISPR family to 107 and a CRISPR repeat to a further 16, so few candidates correspond to annotated RNA.

Fifteen candidate families carried signal in two species against an expectation of about 1.0 by chance. Across the 580 families that two species could test, two pass a 5% false discovery rate: a snoR9 C/D box family in Thermococcus (q = 0.036), which is a known RNA, and a protein-like family in Saccharolobus (q = 0.045). Neither remains significant in the sensitivity analysis described in Methods, so neither is a robust two-species result. We examined three Haloferax families further (table below; Figures 6 and 7) because they have no Rfam assignment and no protein alignment, and are transcribed from the same strand in Haloferax volcanii and H. mediterranei. None of the three passes the false discovery rate threshold, so they are examples for follow-up and not statistically established two-species RNAs. A fourth unassigned Haloferax family (363376, p = 0.0039) ranks above them in the two-species test and was not included in the structure analysis. RNAcode found no coding segment at 5% significance in any of the three. RNAz on 120-column windows called conserved structure in all three. An R-scape covariation test found one significantly covarying base pair in family 555215 and none in the other two. The alignments contain few substitutions per base pair, so this test has little power; the consensus folds rest on thermodynamics and RNAz and are not established by covariation.

| Family | 555215 | 585292 | 555839 |
|---|---|---|---|
| Length (nt) | 435 to 441 | 197 to 303 | 293 to 315 |
| Identity over aligned positions | 75% | 91% | 82% |
| Two-species test, p (q) | 0.035 (0.50) | 0.0095 (0.26) | 0.016 (0.33) |
| RNAz windows with P > 0.9 | 7 of 18 | 2 of 10 | 1 of 14 |
| Best structure conservation index | 0.88 | 0.91 | 0.93 |
| Consensus base pairs | 115 | 81 | 104 |
| Significantly covarying pairs (R-scape) | 1 | 0 | 0 |
| Lowest RNAcode p | 0.89 | 0.83 | 0.82 |

**Figure 6.**
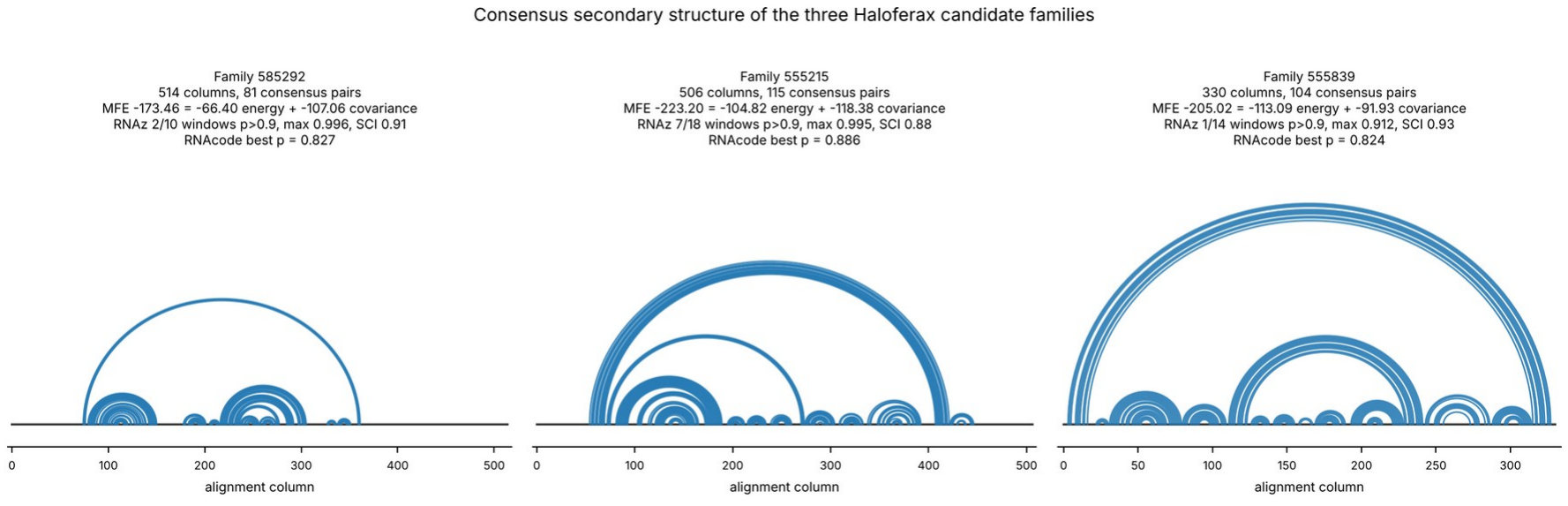
Consensus secondary structure of the three Haloferax candidate families. Each arc joins a pair in the RNAalifold consensus fold of the family alignment. The headings give the alignment length, the number of consensus pairs, the split of the consensus free energy into energy and covariance terms, the RNAz windows with RNA-class probability above 0.9 and the best structure conservation index, and the lowest RNAcode p value. The covariance term is a pseudo-energy and is not a statistical test of covariation.

The tier A set is dominated by Haloferax and Thermococcus, which is where the deepest and most varied RNA-seq data sit, so the grading reflects data availability as much as biology. Of the 20 unassigned tier A regions, 18 lie in Haloferax; the remaining two are a 1,057-nucleotide region in Methanosarcina mazei and its 886-nucleotide counterpart in M. barkeri, which belong to one family.

**Figure 7.**
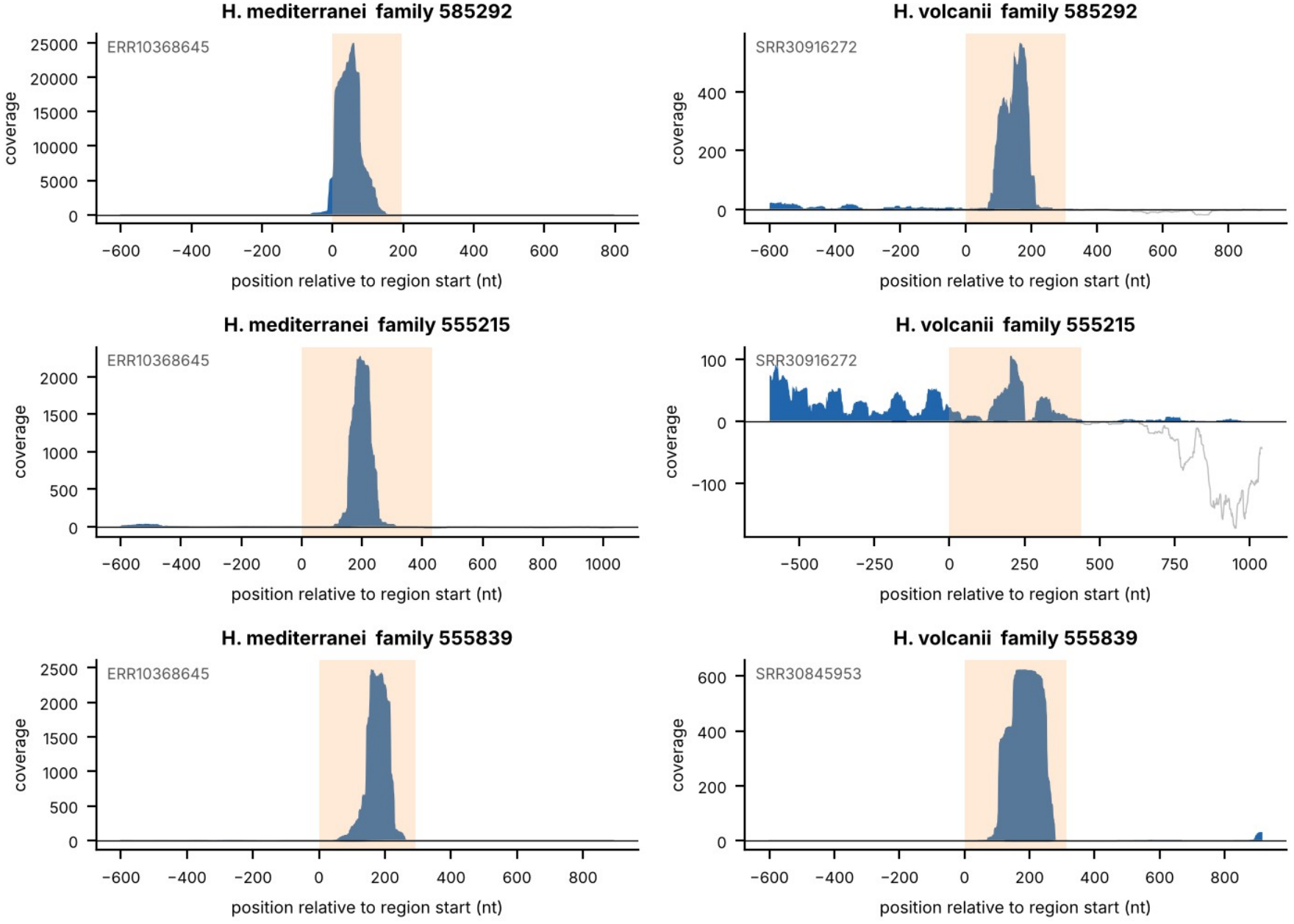
The three Haloferax families. Coverage on the called strand (blue, filled) and the opposite strand (grey, below the axis) for the run with the strongest signal in each species. The shaded band marks the candidate region; the x-axis is position relative to its start. The call compares the peak inside the region with coverage in the 30-nt windows just outside each boundary; coverage further out is not part of the rule. For family 555215 in H. volcanii the call rests on SRR30916272 (peak 97, flank 26) and the unstranded SRR5198906 (peak 31, flank 2); a third run, SRR39596709 (peak 64, flank 32), does not pass.

### Families of proteins that no Pfam family matches

The 260,562 proteins without a Pfam family cluster into 88,729 sequence families at 30% identity and 70% coverage. Most are small: 58,173 contain a single protein and may include prediction artefacts. Conservation across species is the filter that matters.

| Present in at least | Families | Proteins |
|---|---|---|
| 2 species | 23,369 | 182,289 |
| 5 species | 6,787 | 128,600 |
| 10 species | 3,226 | 96,526 |
| 50 species | 179 | 20,277 |
| 100 species | 55 | 10,129 |

Absence from Pfam does not mean absence of knowledge. Matching family members against UniProt protein names showed that 1,075 of the 3,226 families conserved in ten or more species already carry an informative name or an InterPro signature. The largest family of all, present in 243 species, is named RPA family protein in UniProt. Removing these leaves 2,151 dark families, in which fewer than 30% of members are named and fewer than 10% carry an InterPro signature, of which 67 are present in 50 or more species and 8 in 100 or more.

For function we used genomic context. Taking one member per species, or one per genus for widely distributed families, we counted Pfam families within four genes of a family member and tested each association against that genome’s own gene composition. 320 families have at least one non-DUF association with adjusted p < 0.01 that reaches 50% of tested genomes and spans two or more archaeal orders.

These associations are hypotheses. The first two examples below recover known functions, which shows what the procedure can find; the others have not been tested. The family beside AmoA and AmoC carries a provisional UniProt name (putative ammonia monooxygenase-associated protein) in a minority of its members, so that association is not a new observation on its own.

| Family (representative: genome, start) | Length (aa), species | Neighbours (genomes with / tested) | UniProt naming |
|---|---|---|---|
| NZ_CP021848.1, 1755108 | 103, 22 | V_ATPase_I, ATP-synt_C, vATP-synt_E (22/22) | V-type ATP synthase subunit H |
| NZ_CP036172.1, 375660 | 159, 10 | T2SSE, ATPase, archaellin (8/8) | Flagellar protein FlaF |
| NZ_CP087714.1, 465694 | 105, 12 | Cas5d, DevR (12/12), Cas3 (10/12), Cas4 (9/12) | none |
| NZ_CP067007.1, 623823 | 154, 22 | TatC, TatA (7/8) | none |
| NZ_CP007026.1, 258494 | 120, 21 | AmoA (21/21), AmoC (15/21) | provisional, minority of members |

We obtained AlphaFold models for 296 of the dark families through UniProt accessions of their members. 247 models have mean pLDDT of 70 or higher and 128 of 85 or higher. High model confidence is consistent with folded proteins but does not show that a gene is expressed or what it does. 174 dark families have both a structure and a neighbourhood hypothesis.

**Figure 8.**
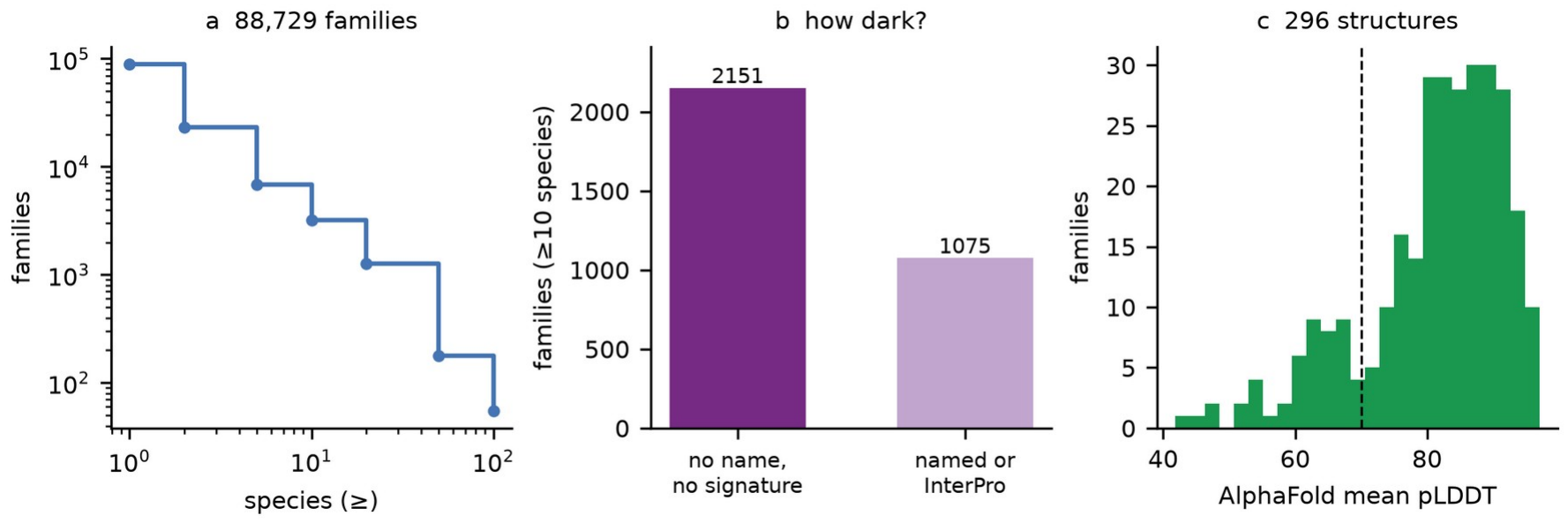
Families of unannotated proteins. Left, families by the number of species they occur in. Middle, of the 3,226 families present in ten or more species, 2,151 are dark (fewer than 30% of members named, fewer than 10% with an InterPro signature). Right, mean pLDDT of the 296 AlphaFold models.

### Families with no detectable homolog in UniProt or Swiss-Prot searches

A family can be missing from Pfam and still have close relatives in sequence databases. To find families without them, we took the 1,805 families that occur in at least three species, have no member identical to a UniProt entry and have a representative of at least 40 residues, and searched each representative against 1.8 million archaeal UniProt proteins. For 327 families the representative had no hit at E < 10^-3, and none of those 327 hit any of the 576,073 reviewed Swiss-Prot entries, which include bacteria, eukaryotes and viruses as well as archaea.

Whether these are genes is the next question. A coding sequence under purifying selection accumulates fewer substitutions that change the protein than substitutions that do not. We computed dN/dS for pairs of members from different species and took the median for each family. For 258 families the comparison was possible, with a median of 0.52 across them, and 118 had a median dN/dS below 0.5 and a median p below 0.05.

As a control, reading the same alignments out of frame should remove the coding signal, and it does.

| Alignment read | Median dN/dS | Share below 0.5 |
|---|---|---|
| Candidate families, correct frame | 0.52 | 47% |
| Candidate families, +1 frame | 1.07 | 3% |
| Candidate families, +2 frame | 1.36 | 2% |
| Annotated controls, correct frame | 0.42 | 70% |
| Annotated controls, +1 frame | 1.09 | 1% |
| Annotated controls, +2 frame | 1.47 | 1% |

The 118 families comprise 500 proteins across 184 genomes and 49 genera. They are small, with a median of 62 residues and a maximum of 515, which is consistent with short genes being the ones that homology searches and annotation pipelines most often miss. Eighty-nine are confined to a single genus, 29 span two or more, and one spans seven.

We do not claim that these sequences are absent from all databases. They come from public genomes. What we report is that they form conserved families whose representatives have no detectable homolog in the two databases searched and whose members show signs of selection on the encoded protein. Only representatives were searched, and NCBI nr was not searched.

**Figure 9.**
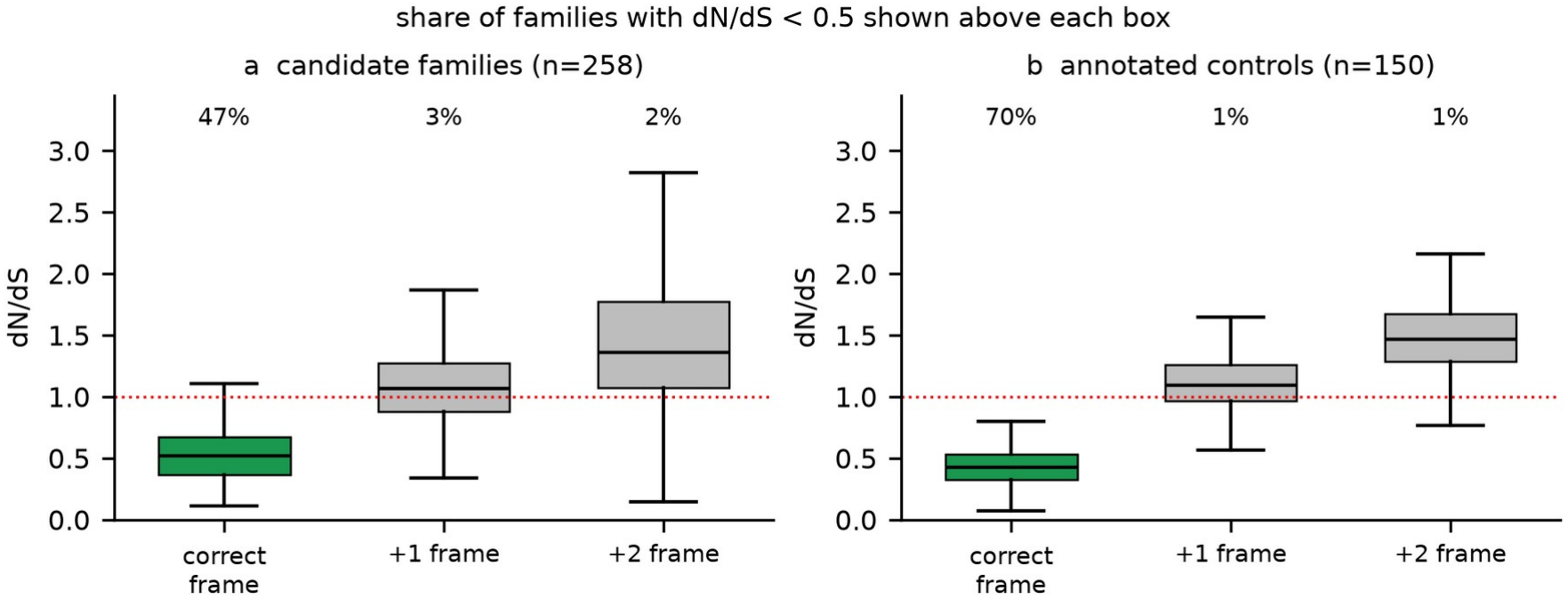
The reading-frame control. Left, the 258 candidate families that could be tested. Right, 150 annotated families of similar size and species spread. Reading the same alignments out of frame removes the selection signal in both sets.

## Discussion

The result we would defend is narrow and testable: in 22 archaeal species, conserved intergenic regions carry transcription signal more often than other intergenic regions of the same genome and length, and the signal-bearing set includes 30 regions that repeat across species and 161 that repeat across independent studies of one species. The same test recovers about a third of the regions that Rfam already annotates, which lets a reader judge the rest.

Three parts of the procedure affect what the numbers mean. Candidates are scored against other intergenic regions of the same genome rather than against an absolute read count. Strandedness is determined for each run, which matters because 44 of 64 runs were antisense and 13 unstranded. Reproducibility is graded across independent studies rather than replicates, which separates 161 regions from 480 that rest on a single study.

The limits of the evidence should be stated as plainly. The background model already predicts 438 of the 671 signal calls, an excess of only 233, so an individual call, particularly in tier C, may well be spurious. We have no experimental evidence of function for any candidate. The three Haloferax families have RNAz support and no coding signal in RNAcode, but no convincing covariation support, and none passes multiple-testing correction in the two-species test. Ribosome profiling in H. volcanii has found ribosome occupancy on some small RNAs (Gelsinger et al. 2020; Dallon et al. 2025), so the absence of a coding signal does not prove that a region is never translated.

The protein results apply to complete archaeal genomes an approach that larger metagenomic studies established (Vanni et al. 2022; Rodriguez del Rio et al. 2024). Protein families of unknown function have been catalogued across 1,179 archaeal genomes from a mixture of isolates and metagenome-assembled genomes (Meheust et al. 2022) and, at a far larger scale, across global metagenomes (Aplakidou et al. 2026). The 2,151 dark families and the 118 families without detectable homologs are an archaea-specific resource tied to transcription-tested genomes, not a new method.

The obvious next step is experimental. Northern blots or targeted RNA-seq on the three Haloferax families would settle whether they are discrete transcripts, and H. volcanii is tractable enough for deletion strains. For the protein families, the 118 with selection evidence and small size are reasonable candidates for a targeted proteomics search, which would convert a computational claim into an observation.

## Limitations

- Transcription evidence covers 22 of the 479 genomes and comes from public runs that differ in depth, library type and growth condition; calls in species with a single study are the least certain.
- A coverage peak shows transcription within a region but does not define transcript boundaries, independence from neighbouring genes or function.
- The dN/dS filter combines uncorrected Nei-Gojobori proportions with a median pairwise p value. It is intended as a screen, not as a family-level test corrected for the number of families.
- Homology searches covered archaeal UniProt and Swiss-Prot. NCBI nr and environmental metagenomes were not searched, so the 118 families are defined relative to these databases.
- Genes were predicted computationally and only the primary record of each genome was analysed, so some short genes may be missed or overcalled and plasmid-borne sequences are not included.
- Functions inferred from structure and gene neighbourhood, and the transcription of the candidate RNAs, remain to be tested experimentally.

## Methods

### Genomes and protein annotation

Analyses were restricted to the primary sequence record of each of 479 complete archaeal genomes, in almost every case the chromosome, downloaded from NCBI. Plasmids and secondary replicons deposited as separate records were not included, so all counts refer to these 479 records. Protein-coding genes were predicted with pyrodigal (Larralde 2022), an interface to Prodigal (Hyatt et al. 2010), in single-genome mode trained on the longest sequence of each assembly, giving 1,361,739 proteins (predictions on two assemblies were reproduced exactly with pyrodigal 3.7.1). Proteins identical to a UniProt entry with a Pfam cross-reference took that annotation. All others were searched against Pfam 39.0 (Paysan-Lafosse et al. 2025) with pyhmmer hmmsearch (Larralde and Zeller 2023; HMMER, Eddy 2011) at family gathering cutoffs. Those that matched a UniProt entry without a Pfam cross-reference (177,040) were first clustered at 90% identity with mmseqs2 linclust, and hits to representatives were propagated to cluster members. Each protein was assigned the family of its best-scoring hit.

Intergenic regions were the intervals between predicted genes. Regions overlapping an RNA or regulatory feature in the NCBI annotation were labelled as known. Regions of at least 80 nt were compared using 14-mer MinHash sketches of 64 hashes; pairs sharing at least two minimizers and with an estimated Jaccard similarity of at least 0.20 were joined by single linkage. Candidate families were clusters of at least five regions with no annotated RNA, a mean of at most 1.3 regions per genome and no more than two from any one genome.

### RNA-seq selection and mapping

Runs were selected from ENA metadata, preferring Illumina RNA-seq, ncRNA-seq, ssRNA-seq or miRNA-seq libraries with more than 1.5 million reads, and excluding by study and sample title Ribo-seq, TEX, term-seq, dRNA-seq, CLIP, nascent-RNA, ChIP, virus or phage infection, metagenomic, co-culture and dual-RNA experiments. Up to four runs were taken per species, from different studies where possible. Seven species had no run meeting these criteria. For these the criteria were relaxed to Illumina RNA-seq availability alone, adding twelve runs: SRR2076722 and SRR2076726 (Thermococcus thermotolerans), SRR21749734 and SRR21749736 (Natrinema pallidum), SRR7734342 and SRR8594172 (Methanobacterium formicicum), SRR28614785 and SRR28614789 (Natronorubrum daqingense), SRR37101322 and SRR37101323 (Methanolobus sp. ZRKC1), SRR36621183 (Methanobrevibacter smithii) and SRR20083124 (Halorubrum sp. 2020YC2). Two of these are from co-cultures, one has 365,164 reads, and four carry a genomic or single-cell library source in the archive record. All analyses were therefore repeated on the 52 runs meeting the primary criteria. This sensitivity analysis gives 652 regions with signal against 438 expected, a Cochran-Mantel-Haenszel odds ratio of 1.76 over other intergenic regions, 25 of 60 Rfam-assigned candidates recovered (60 rather than 91 because the seven species with only relaxed-criteria runs drop out of testing), and tiers of 26, 163 and 463 regions; 13 families carry signal in two species against about 1.0 expected, none of which passes a 5% false discovery rate. Reads were streamed from ENA and aligned with bowtie2 2.5.5 (Langmead and Salzberg 2012; --local --very-fast-local) against the matching genome until one million uniquely mapped reads (MAPQ of at least 10) were obtained or four million reads had been consumed. Per-base coverage was accumulated for each strand.

### Strandedness and the transcription test

For each run, coverage over predicted coding genes was summed on the coding and non-coding strands; the median per-gene sense fraction classified the run as sense (at or above 0.8), antisense (at or below 0.2) or unstranded. Antisense runs were strand-flipped; unstranded runs were scored on summed coverage without strand.

For every intergenic region of at least 50 nt, the maximum 30-nt mean coverage inside the region was compared with the 30-nt means immediately outside each end. A region was called in a run when the internal maximum reached 10 and exceeded both flanks by a factor of three. A logistic model with log(length/200), its square and genome indicators (ridge penalty 0.2 on the genome terms) was fitted on non-candidate intergenic regions only and used to predict a background probability for each region. In non-candidate regions, observed and expected calls agreed overall (717 and 717, by construction) and reasonably across deciles of predicted probability (top decile 443 observed, 462 expected; departures of up to about 40% in smaller deciles). Enrichment of candidates was tested by Cochran-Mantel-Haenszel stratified on genome and length class. Tier A regions belong to a family with signal in at least two species, tier B to two or more independent studies of one species and tier C to one study. Family-level significance used a Poisson-binomial tail probability over per-species background probabilities, with Benjamini-Hochberg correction across the 580 families testable in two or more species.

### Classification of signal-bearing regions

Candidate regions were scanned against Rfam 15.2 (Ontiveros-Palacios et al. 2025) with cmscan from Infernal 1.1.5 (Nawrocki and Eddy 2013; --cut_ga --rfam --nohmmonly), and against the study’s proteins with mmseqs2 translated search at E < 10^-5. Family members were aligned with MAFFT 7.526 (Katoh and Standley 2013), and identities are reported over aligned positions. RNAz 2.1.1 (Gruber et al. 2010) was run on 120-column windows sliding 40 columns (rnazWindow, four to six sequences, maximum gap fraction 0.5), on both strands. Windows outside the z-score range of the classifier were not used; whole-alignment scores are not reported because these GC-rich alignments fall far outside that range. Consensus structures came from RNAalifold with RIBOSUM scoring (ViennaRNA; Lorenz et al. 2011). Covariation was tested with R-scape 2.0.4 (Rivas et al. 2017) on the consensus structure at its default E-value threshold of 0.05. Coding potential was tested with RNAcode 0.3.1 (Washietl et al. 2011), and the lowest p value over all predicted segments is reported.

### Unannotated protein families

Unannotated proteins were clustered with mmseqs2 easy-cluster (Steinegger and Soding 2017) at 30% identity and 70% coverage. Family members were matched to UniProt entries (The UniProt Consortium 2025) by exact sequence; families were called dark when fewer than 30% of matched members carried an informative protein name and fewer than 10% carried an InterPro signature. For neighbourhood analysis, one member per species (one per genus for families spanning eight or more genera) was taken, Pfam families within four genes were counted, and each association was tested against that genome’s own family frequencies by a binomial tail probability with a conservative multiple-testing factor. Structures were taken from the AlphaFold database by UniProt accession (Jumper et al. 2021; Varadi et al. 2024).

### Homology searches and selection test

Queries were the representatives of the 1,805 families present in at least three species, with no member identical to a UniProt entry and a representative of at least 40 residues. They were searched with mmseqs2 (-s 7, E < 10^-3, at most 20 targets) against 1,815,564 archaeal UniProt proteins and against 576,073 reviewed Swiss-Prot entries. For the selection test, one member per species was taken. Each of the first six members was paired with each later member up to the twelfth (at most 51 pairs per family). Protein pairs were aligned globally with BLOSUM62 (gap open -11, extension -1) and codons were mapped onto the alignment. Pairs with fewer than 25 aligned codons or fewer than 8 differences were dropped. Synonymous and non-synonymous sites and differences were counted by the Nei-Gojobori method (Nei and Gojobori 1986) over all substitution paths that avoid stop codons, and dN/dS was taken as the ratio of the two proportions without Jukes-Cantor correction. Each pair was tested with a one-sided Fisher exact test, and each family was summarised by the median ratio and median p value. The frame control used the same scoring with fewer pairs (each of the first four members with each later member up to the eighth, at most 22), first in the correct frame and then after offsetting each aligned block by one or two bases. It gave the same 258 testable families: in the correct frame 122 (47%) had a median dN/dS below 0.5, and 118 of these also had a median p below 0.05, as in the main test. The table reports the share below 0.5. None of the 500 members of the 118 families overlaps another predicted gene on either strand by half its length or more, so the signal is not carried by an overlapping gene in another frame. Annotated controls were 150 families drawn at random from those with at least half of members named in UniProt, median length under 130 residues and three to eight species, using up to five members each.

### Phylogeny

35 Pfam families present as single copies in at least 99% of genomes were aligned with pyhmmer hmmalign, trimmed to match states present in half the sequences, concatenated to 4,371 columns and used to infer a tree with FastTree 2.2.0 (Price et al. 2010) under the LG model with gamma rates.

### Data, code and assistance

Genomes, RNA-seq runs and reference databases are public (NCBI, ENA, Pfam 39.0, Rfam 15.2, UniProt and the AlphaFold database, accessed December 2026). Run and study accessions are listed in S1 and genome accessions in S19. Supplementary files S1 to S19 and the analysis scripts accompany this manuscript. [Repository link or DOI to be added before submission.]

The software used and its versions are given in Methods; analysis scripts in Python are included with the supplementary material.

## Funding

This research received no specific grant funding.

## Competing interests

We declare no competing interests.

## Supplementary files

| File | Contents | Rows |
|---|---|---|
| S1_rnaseq_libraries.tsv | The 64 runs: accession, study, species, depth, sense fraction over coding genes, strandedness call | 64 |
| S2_ncrna_candidate_regions.tsv | The 671 regions with signal: coordinates, strand, length, GC, tier, class, runs and studies supporting, peak coverage, family, Rfam hit, sequence | 671 |
| S3_ncrna_tierAB_sequences.fasta | Sequences of tier A and B regions matching neither Rfam nor a protein | 120 |
| S4_unannotated_protein_families.tsv | All families of proteins without a Pfam family: size, genomes, species, genera, phyla, median length, InterPro fraction, UniProt name fraction, most common name, dark flag | 88,729 |
| S5_neighbourhood_hypotheses.tsv | Significant neighbour associations: family, neighbouring Pfam family, genomes with and tested, fraction, same-strand fraction, background rate, p values, archaeal orders | 12,742 |
| S6_alphafold_models.tsv | AlphaFold models retrieved: family, UniProt accession, model length, mean pLDDT, fraction of residues above 70 | 296 |
| S7_families_without_homologs.tsv | The 327 families with no archaeal UniProt homolog: size, species, genera, median length, dN/dS, p value, mean identity, Swiss-Prot result | 327 |
| S8_members_of_118_families.tsv | Every protein in the 118 families: identifier, genome, organism, species, genus, length, UniProt accession and name where one exists | 500 |
| S9_representatives_118_families.fasta | Representative sequence of each of the 118 families, with species count and dN/dS in the header | 118 |
| S10_dark_families_with_hypotheses.tsv | Dark families that have both a structure and a neighbourhood hypothesis | 174 |
| S11_ncrna_secondary_structures.tsv | Minimum free energy and dot-bracket fold of every signal-bearing region | 671 |
| S12_uniprot_archaea_search.tsv | Hits of the family representatives against archaeal UniProt | 13,932 |
| S13_swissprot_search.tsv | Swiss-Prot hits of the 1,805 queried representatives; none belongs to the 327 families | 215 |
| S14_alphafold_models.zip | Predicted structures of the unannotated families, as PDB files | 296 files |
| S15_family_alignments_structures.zip | Alignments, windows and raw tool output, including R-scape, for the three Haloferax families | 43 files |
| S16_rnaz_windows.tsv | Every RNAz window, both strands, with z-score, conservation index and probability | 42 |
| S17_consensus_structures.txt | RNAalifold consensus sequence and fold for each of the three families | 3 |
| S18_rnacode_coding_potential.tsv | Every coding segment RNAcode predicted, with its score and p value | 26 |
| S19_genome_accessions.tsv | Sequence accession and description of every genome analysed | 479 |

## Notes

https://doi.org/10.5281/zenodo.25632900

### Competing Interest Statement

The authors have declared no competing interest.

